# *In Silico* Profiling of Pollutant Interactions with Mitochondrial Proteins and a Graphene Oxide-Based Carbonaceous Surface Model

**DOI:** 10.64898/2026.12.14.774087

**Authors:** Vikas Gurjar, Unnati Srivastava, Rupal Kushwah, Ravi Prakash Tiwari, Debabrata Dash, Ram Kumar Nema, Rajnarayan Tiwari, Prabha Garg, Rupesh K. Srivasatava, Pradyumna Kumar Mishra

**Author notes:** Author for Correspondence: **Prof. (Dr.) Pradyumna Kumar Mishra**, MS, PhD (UOR/AIIMS), Visiting Fellow (WISc-Israel, OU-Japan, RSF-Russia, NIOM-Poland, NWU-South Africa), Fulbright-Nehru Fellow (USA), AIMF Fellow (DBT-Wellcome Trust & AAS), FAMS, **Scientist-G and Professor (Faculty of Medical Research, AcSIR),** Head, Division of Environmental Biotechnology, Genetics & Molecular Biology (EBGMB), ICMR-National Institute for Research in Environmental Health (NIREH), Bypass Road, Bhauri, Bhopal - 462 030 (MP), India. Authors contributed equally (Vikas Gurjar, Unnati Srivastava, Rupal Kushwah, Ravi Prakash Tiwari).

## Abstract

Polycyclic aromatic hydrocarbons (PAHs) are ubiquitous contaminants of incomplete combustion, associated with carbonaceous particulate matter, transformation products and airborne nanoparticulate-associated emerging contaminants. These pollutants can cause mitochondrial toxicity, while association with carbonaceous particles may affect their biological availability. Recent work on nanoplastics and airborne nanoparticulates indicates particle-specific effects on mitochondrial homeostasis, oxidative stress and mitoepigenetic responses, and our earlier observations showed distinct mitochondrial oxidative and epigenetic responses to carcinogenic benzo[a]pyrene and non-carcinogenic anthracene. We explored predicted interactions of selected PAHs, transformation products and airborne nanoparticulate-associated chemicals with mitochondrial protein receptor preparations, and their association with a carbonaceous surface, represented by our newly developed graphene oxide-based carbonaceous interface model, a systematic framework for surface association behaviour. Docking of 72 ligand entries with the Glide module of Schrödinger Suite 2025 gave 2,408 scores. After excluding one chemically unspecified “Fragment” entry, 71 named ligands and 2,376 docking records across 35 receptor preparations remained; 218 met a docking score threshold of ≤ −7.0. Selected complexes were assessed by Prime MM/GBSA and molecular dynamics, using protein and ligand root-mean-square deviation (RMSD) and protein root-mean-square fluctuation (RMSF). Surface association was assessed by docking to the platform. Among named compounds in the MM/GBSA subset, bis(2-ethylhexyl) benzene-1,2-dicarboxylate bound to receptor preparation 5XTB showed the most negative binding energy (−84.251 kcal/mol). Molecular dynamics showed complex-dependent structural variation, with large deviations in the 5XTB complex, indicating that favourable static scores did not necessarily imply minimal structural change. In surface docking, 3-hydroxyindeno[1,2,3-cd]pyrene gave the most negative GlideScore (−11.042). Our findings link pollutant-protein interaction profiles with carbonaceous surface association and demonstrate the utility and applicability of our model, providing a basis for examining, in future studies, how carcinogenic and non-carcinogenic PAHs may differ in molecular behaviour. Further experimental validation is necessary to establish the biological relevance of these predictions.

## 1. Introduction

Polycyclic aromatic hydrocarbons (PAHs) constitute common contamination products from the combustion processes which are often connected with carbonaceous particulate matter. Their biological effects depend on chemical structure, transformation and conditions of exposure. Comparisons of biological effects in peripheral lymphocytes under benzo[a]pyrene and anthracene revealed distinct effects on mitochondria and epigenome and constituted a foundation for research of chemical-specific effects on mitochondrial functions (Bhargava et al., 2020). However, no information is available concerning the proteins of mitochondria potentially responsible for recognition of pollutants. The current study is the next step in development of this experimental base in terms of computational analysis of protein-pollutant interactions.

Environmental transformation and biological metabolism lead to formation of hydroxylated, epoxide, dihydrodiol and quinone derivatives of pollutants with dissimilar polarity, redox properties and sites of molecular interactions (Lammel et al., 2020; Pietrogrande et al., 2022). This variety of compounds might explain dissimilar mitochondrial effects. Experimental data confirming the connection between chemically-induced mitochondrial oxidative stress and DNA methylation, histone modifications and microRNAs’ expression reveal the wide spectrum of regulatory effects of mitochondrial disturbance (Mishra et al., 2014). At the same time, similar biological results might be induced by distinct mechanisms and it is necessary to distinguish the injury caused by molecular interactions from the injury itself.

Electron transport and ATP synthesis, metabolite transportation and maintenance of mitochondrial functioning are the processes performed by mitochondrial proteins which might be considered as the object of this research. Ultrafine particulate matter was found to affect redox homeostasis of mitochondria, activity of respiratory chain enzymes and DNA damage response in peripheral lymphocytes (Bhargava et al., 2018). The association with particles is another determinant of pollution exposure since black carbon is known to strongly sorb organic pollutants leading to change of their concentrations and distribution (Cornelissen et al., 2005).

The biological effects of particulate association are situational in nature. Reduced toxicological activity and modifications in PAH location and mitochondria have been observed in the interaction between nanoplastics and PAHs (Trevisan et al., 2019, 2020). Moreover, ultrafine particulate matter, black carbon, and polystyrene nanoplastics showed both common and particulate-specific stress reactions in the mitochondria (Mishra et al., 2026a). This Trojan horse effect hence needs to be considered independently for each stage, including surface association, uptake, release, and target access. Favourable surface association does not imply mitochondrial delivery.

Experimental results in other studies further link particulate interaction with inflammation and epigenetic modulation. NF-κB-related epigenetic changes occurred with ultrafine particles, while diverse polymeric nanoplastics caused different mitochondrial and mitoepigenetic effects (Bhargava et al., 2019; Mishra et al., 2026b). This shows the significance of studying pollutant molecules while distinguishing their interactions from the particles as whole. The molecular docking, MM/GBSA calculations, and molecular dynamics analysis may be used to identify the potential interactions, though the model-dependent outputs should not be treated as binding affinity or inhibition (Genheden & Ryde, 2015).

In this regard, the present study explored the interaction between selected PAHs, transformation products, and nanoparticulate-associated compounds and mitochondrial receptors. The use of graphene oxide as an interface model, based on a carboxyl functional group, was used separately to evaluate the predicted interaction of pollutants and the surface. The aim was to identify potential interactions, analyse selected complexes structurally and consider surface associations in a specific interface model.

## 2. Materials and Methods

### 2.1. Study design and computational workflow

In the present study, we developed and applied a graphene oxide-based carbonaceous surface model to investigate the predicted surface association of selected environmental pollutants. Carboxyl-functionalized graphene oxide served as a simplified oxidized carbonaceous interface for this analysis. The research study involved an integrated computational analysis of interactions between environmental pollutants and their metabolites with specific mitochondrial proteins. This process included pollutant selection, ligand preparation, selection and preparation of mitochondrial target proteins, molecular docking, MM/GBSA rescoring, and MD simulations of selected pollutant-protein complexes. Additional complementary molecular docking was carried out against a carbonaceous model to examine pollutant-surface interaction consistent with the black carbon-based Trojan horse hypothesis. This analysis focused on two molecular mechanisms: pollutant binding to carbonaceous surfaces and pollutant binding to mitochondrial proteins. We used these analyses to select candidate interactions for further consideration.

### 2.2. Pollutant selection and ligand-library construction

We collected relevant PAHs, plastic-associated additives, monomers, and other contaminants from the Comparative Toxicogenomics Database and peer-reviewed articles. The selected parent compounds totaled 35 in number. The candidate biotransformation products were generated through BioTransformer based on the previously proposed computational metabolism prediction workflow (Djoumbou-Feunang et al., 2019). Parent compounds and selected transformation products were included in a screening library comprising 72 ligand entries, including one chemically unidentified entry labelled “Fragment.” PAHs, hydroxylated, epoxide, dihydrodiol, and quinone metabolites, as well as phthalates, bisphenols, and other plastic-related molecules, were present in the screening library. Metabolites were considered as predicted molecules but not metabolites of the exposure system. Ligands were classified based on the type of parent compound and their association with plastic-related or PAH molecules. “Plastic-related” means that the molecular contaminants belong to the library but not the entire nanoplastic particle. The list of source ligands can be found in Supplementary Data S1. Names and physicochemical properties were extracted from the source library without further verification against the original structures.

### 2.3. Ligand preparation

The ligands that constituted the screening library comprised 72 ligands comprising parents and transformation products of selected parents, as well as contaminants. The ligands comprised PAHs, oxygenated PAH derivatives, phthalates, bisphenols and other plastic-related chemicals. Ligands were prepared using Ligprep from the Schrödinger Suite 2025 software. This involved connectivity check, addition of hydrogens, 3D structure generation and energy minimization based on the OPLS4 force field. Ligands were docked according to the protocol for protein and ligand preparation (Sastry et al., 2013). Ligands were assigned identification numbers throughout the process of docking and rescoring. The chemically unidentified “Fragment” entry was retained in the supplementary source records but excluded from the principal docking summaries and lead-compound interpretation.

### 2.4. Protein preparation

Experimental structures for mitochondrial proteins were collected from the Protein Data Bank (Berman et al., 2000), whereas AlphaFold models were considered when appropriate. Receptors were prepared via the Protein Preparation Wizard tool in Schrödinger Maestro software. Preparation involved bond order assignment, hydrogen atom addition, missing side chain correction, hydrogen bonding network and restrained energy minimization with OPLS4 force field (Sastry et al., 2013). Preprocessing parameters of receptor preparation involved pH value of 7.4. Receptors were labeled individually to differentiate their structural preparation. The prepared receptors’ information was exported in total of 35 receptor preparations, some of which belonged to the same structure. Their labels and IDs are provided in Supplementary Data S2.

### 2.5. Receptor-grid generation and molecular docking

Receptor grids and docking calculations were generated using Glide in Schrödinger Suite 2025 (Friesner et al., 2004). The supplied export contains XP-specific scoring fields for 2,342 records and lacks these fields for 66 records. The original job configurations were unavailable to independently verify the docking precision used for each calculation. The results from the docking process were analyzed using docking scores, total Glide energy, Emodel, Coulombic, and van der Waals terms. Pose viewing was done in Maestro to analyze the orientation of ligands, steric compatibility, and potential molecular contacts. Interactions like hydrogen bonding, hydrophobic interaction, aromatic interaction, and polar interaction were taken into consideration during the interpretation of chosen poses. The threshold docking score value of ≤ −7.0 was set as a criterion for highly scoring interactions. This threshold was regarded as a mere screening criterion and not an experimentally proven affinity threshold. Identifiers of receptors were kept for distinguishing docking results of different receptor preparations.

### 2.6. MM/GBSA binding-energy estimation

Selected docked complexes were evaluated using the Prime MM/GBSA module in Schrödinger to estimate ligand-protein binding energies.

Binding energy was calculated as:

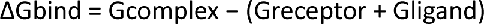

Where Gcomplex, Greceptor, and Gligand refer to the energy of the protein-ligand complex, receptor, and ligand, respectively. Total binding energies as well as van der Waals, lipophilic, electrostatic, and hydrogen-bonding contributions were analyzed. The findings were then applied in optimizing the docking-based approach and viewed as computational predictions as opposed to experimental data on binding affinity or biological inhibition.

### 2.7. Carbonaceous-surface modelling and pollutant association

A model of a carboxyl-functionalized graphene oxide was employed to represent the oxidized carbonaceous surface interface. The model included aromatic carbon clusters and oxygen-bearing functional groups, which offered potential sites for interaction with the pollutant molecules on a nonpolar and polar level. This model was considered as a computational model. It was not suggested that the model would provide the entire morphology, porosity, aggregation state, and chemical heterogeneity of environmental black carbon. The selected pollutants were docked in the specified surface interaction region with the help of Glide. The predicted conformations were evaluated by GlideScore, total Glide energy, and Emodel. Molecular orientations and contact with the aromatic regions and oxygen-bearing groups were analyzed with the help of structural visualization. The three-scoring metrics were considered separately. GlideScore allowed ranking of predicted surface-associated configurations. The total Glide energy and Emodel provided additional information regarding modeled interactions and pose selection. This data could not be considered the actual adsorption energy, equilibrium adsorption capacity, or desorption rate of the pollutants. The described analysis did not consider the energetics and kinetics of desorption. Pollutants with good predictions of interactions in the two instances of carbon surface association and protein binding on mitochondria were selected by qualitative combination of their outcomes. The docking score of the carrier was not subtracted from MM/GBSA of protein binding since the two values were generated by different computational methods.

### 2.8. Molecular dynamics simulations

Molecular dynamics simulations were performed using Desmond within Schrödinger Suite to assess the structural behaviour of selected docked complexes over time (Bowers et al., 2006). Selected complexes involving receptor preparations 8H9P, 8KI3, 5Z62, 5XTB and 5XTC were examined using molecular dynamics simulations. The protein-ligand complexes were solvated in a cubic box with the TIP3P (transferable intermolecular potential 3-point) water model using System Builder in the Schrödinger suite and neutralised using Na+ ions. The system for each docked complex was assigned the OPLS4 force field to generate an accurate starting topology for MD simulation run. The prepared system underwent energetically minimised and were equilibrated for 100 ps using NVT (constant number of particles, volume, and temperature) and NPT (constant number of particles, pressure, and temperature) methods. Each system was energy-minimized and equilibrated using NVT and NPT stages. MD simulations were conducted at 1 bar and 310 K for 100 ns using the Desmond module within the Schrödinger suite. The parameters, such as root-mean-square deviation (RMSD) and root-mean-square fluctuations (RMSF), were used to evaluate the entire 100 ns MD simulation production run. The resulting MD trajectories were analyzed using the Simulation Interactions diagram and the Maestro interface. Molecular dynamics simulations were performed using GPU-accelerated Desmond in Schrödinger Suite 2024-3 on a Linux workstation running Kubuntu 26.04.1 LTS, equipped with an Intel Core i7-11700 processor (8 cores, 16 threads), 64 GB RAM and an NVIDIA GeForce RTX 3060 GPU with 12 GB VRAM.

### 2.9. Molecular dynamics trajectory analysis

The molecular dynamics trajectories were analyzed through the Simulation Interaction Diagram module in Schrödinger Maestro. The protein and ligand root mean square deviations (RMSDs) were jointly analyzed to understand the structural changes that occurred throughout the simulation process. Root Mean Square Fluctuations (RMSFs) of the protein were analyzed to understand which part of the protein showed more positional fluctuations. Interaction diagrams available were analyzed to understand the interactions between the residues and ligands. These analysis techniques helped in understanding the structural behavior of the trajectories.

### 2.10. Data organization and comparative interpretation

The results were structured based on ligands’ identity, receptor preparation names, structural IDs, and pollutants’ groups. Data from docking experiments, summary tables at the target level, and the part that went through MM/GBSA calculations were stored separately. While conducting comparisons, docking score distribution, number of interactions, MM/GBSA ranking, energy calculations, and trajectories of certain systems were considered. However, multiple receptor preparations that corresponded to one structure were not treated as biological replicates. Based on the gathered information, we set priorities for potential pollutant-mitochondrial interactions and formulated the carbon-associated exposure pathway. Molecular interaction was separated from functional inhibition, and the suggested Trojan horse pathway was regarded as a hypothesis. The key docking results did not contain “Fragment” and were performed with 2,376 docked records with scores associated with 71 ligands. Repetitions of receptor preparations were not considered biological repetitions and were only left as the exported docking results. There were some repetitions in the exported score values of receptor preparations, although it was unclear if this was because of calculation repetitions or export repetitions. The missing score values were not replaced by zero values.

## 3. Results

### 3.1. Docking revealed distinct pollutant receptor interaction profiles

After exclusion of “Fragment,” the principal docking summaries included 2,376 scored records representing 71 named ligand entries across 35 receptor preparations. Of these, 218 records met the screening threshold of docking score ≤ −7.0, representing approximately 9.2% of the analyzed records. The interaction matrix varied greatly between different ligands and receptor preparations, with interactions scoring favorably being limited to specific combinations and not evenly distributed throughout the screen (Figure 1). Larger aromatic molecules and oxygenated PAH derivatives scored highly as interacting molecules in several receptor preparations. Small molecules such as chloroethene, chloroacetaldehyde, and prop-2-enenitrile scored poorly in the interaction matrix displayed. There was heterogeneity among plastic-associated compounds, with some specific phthalate-related compounds scoring very favorably in selected receptor preparations. Hydroxy-mono(2-ethylhexyl) benzene-1,2-dicarboxylate produced the most favorable docking score against preparation 5Z62-1, at −11.296, followed by mono(2-ethylhexyl) benzene-1,2-dicarboxylate at −10.698. Among PAH derivatives, 7,8-dihydroxy-7,8-dihydrobenzo[a]pyrene scored −10.276 against preparation 5XTC-4.

**Figure 1.**
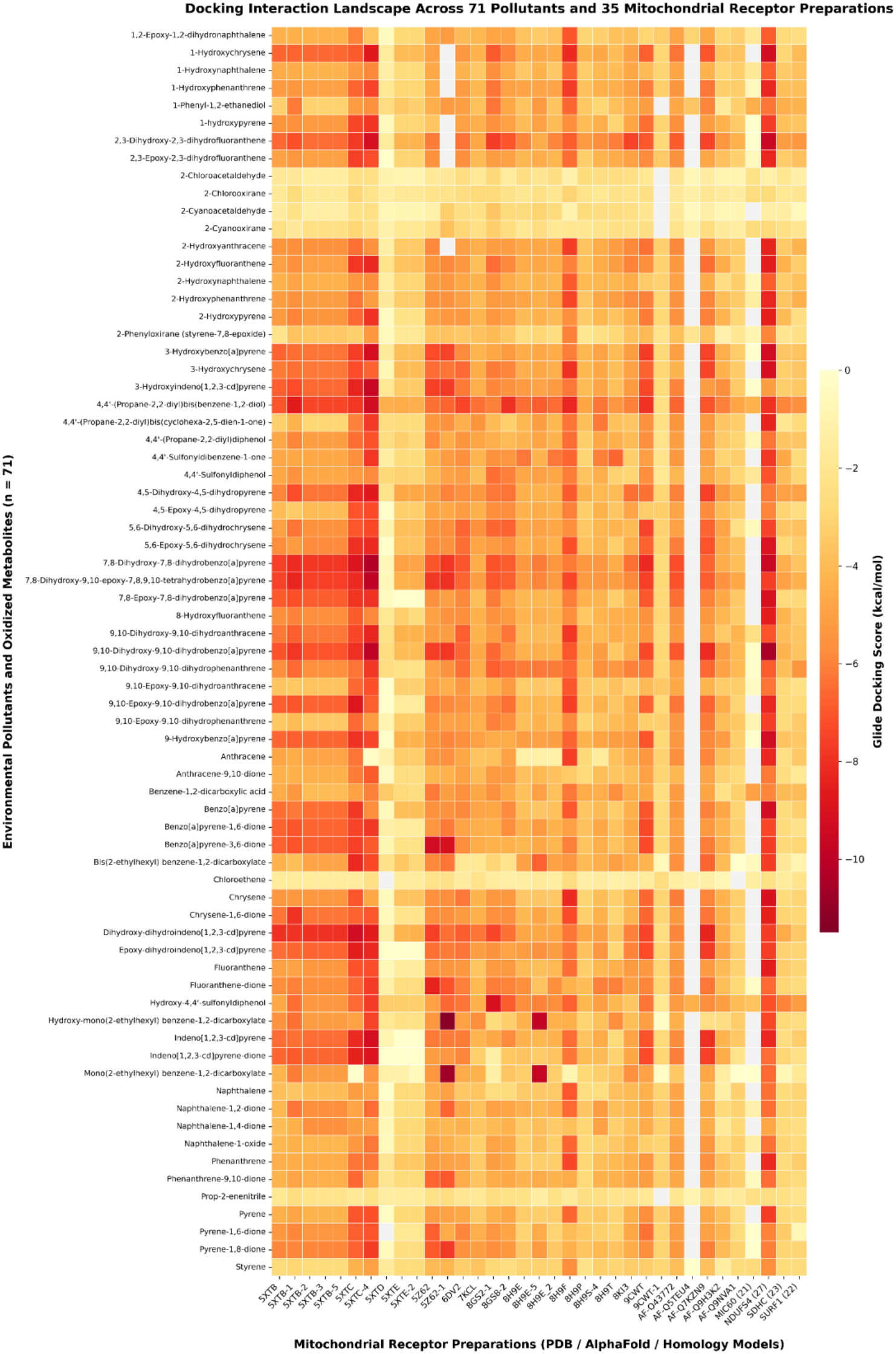
Heatmap of docking scores across environmental pollutants and mitochondrial receptor preparations. Darker red indicates more negative scores.

### 3.2. Representative poses combined aromatic contacts with polar interactions

The chosen interaction diagrams showed diverse patterns of distribution of non-polar and polar interactions around the docked ligands (Figure 2). Aromatic motifs were present in the areas enclosed by hydrophobic and aromatic amino acids, while oxygen-containing substituents made additional directional interactions with neighboring amino acids. Some PAH-based structures had aromatic interactions with phenylalanine and histidine amino acids. Hydroxyl, carbonyl, and carboxyl-containing moieties made hydrogen bonds observed in the illustrated structures. Therefore, the presented structures showed different patterns of aromatic accommodation and polar recognition, not a single common pattern of interaction for all structures. There was a substantial overlap of the category-level docking distributions, though each category had highly-scoring observations (Figure 3). The distributions were compared descriptively; no inferential claim of a difference between pollutant categories was made.

**Figure 2.**
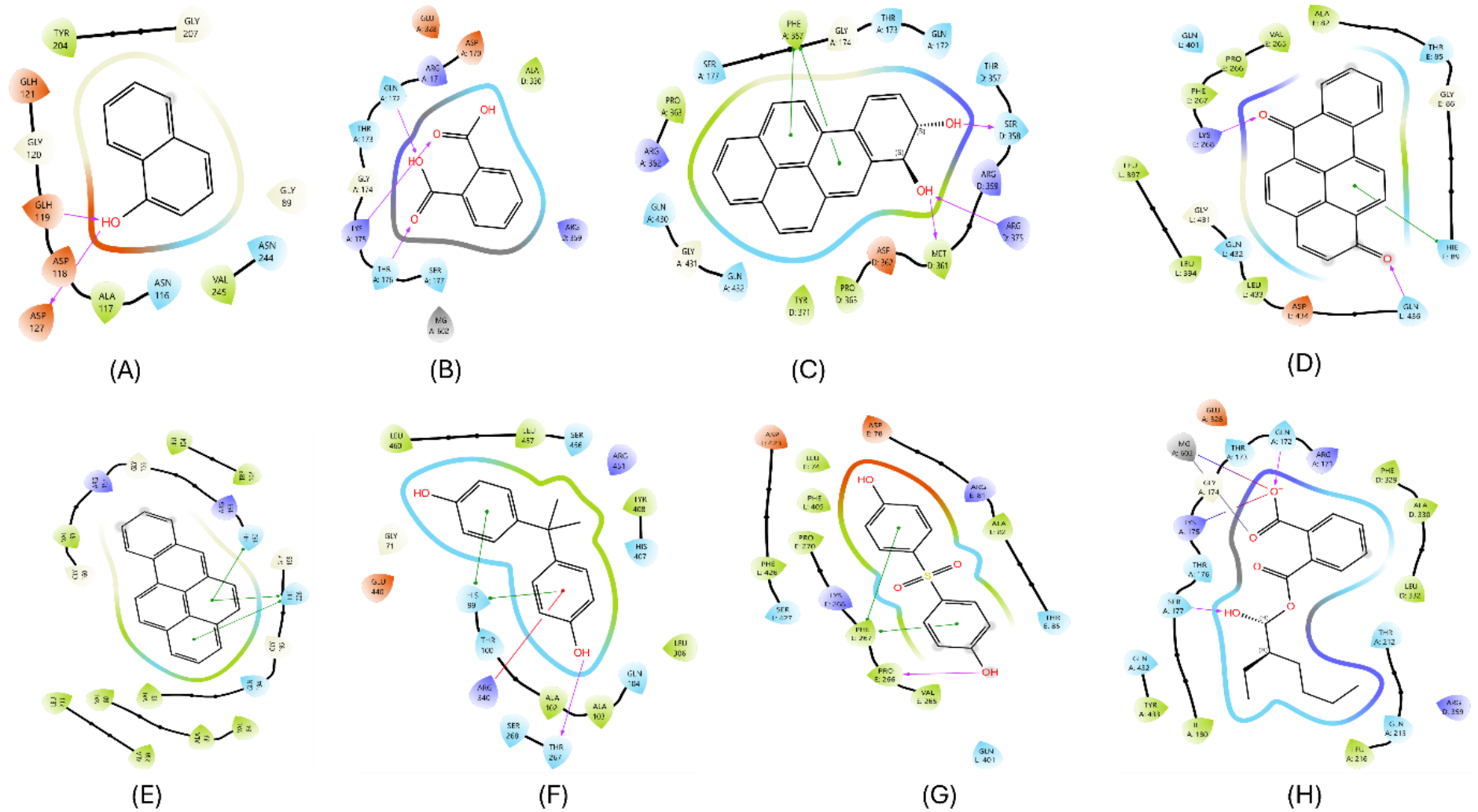
Representative two-dimensional interaction diagrams showing predicted contacts between selected pollutants and mitochondrial receptor preparations.

**Figure 3.**
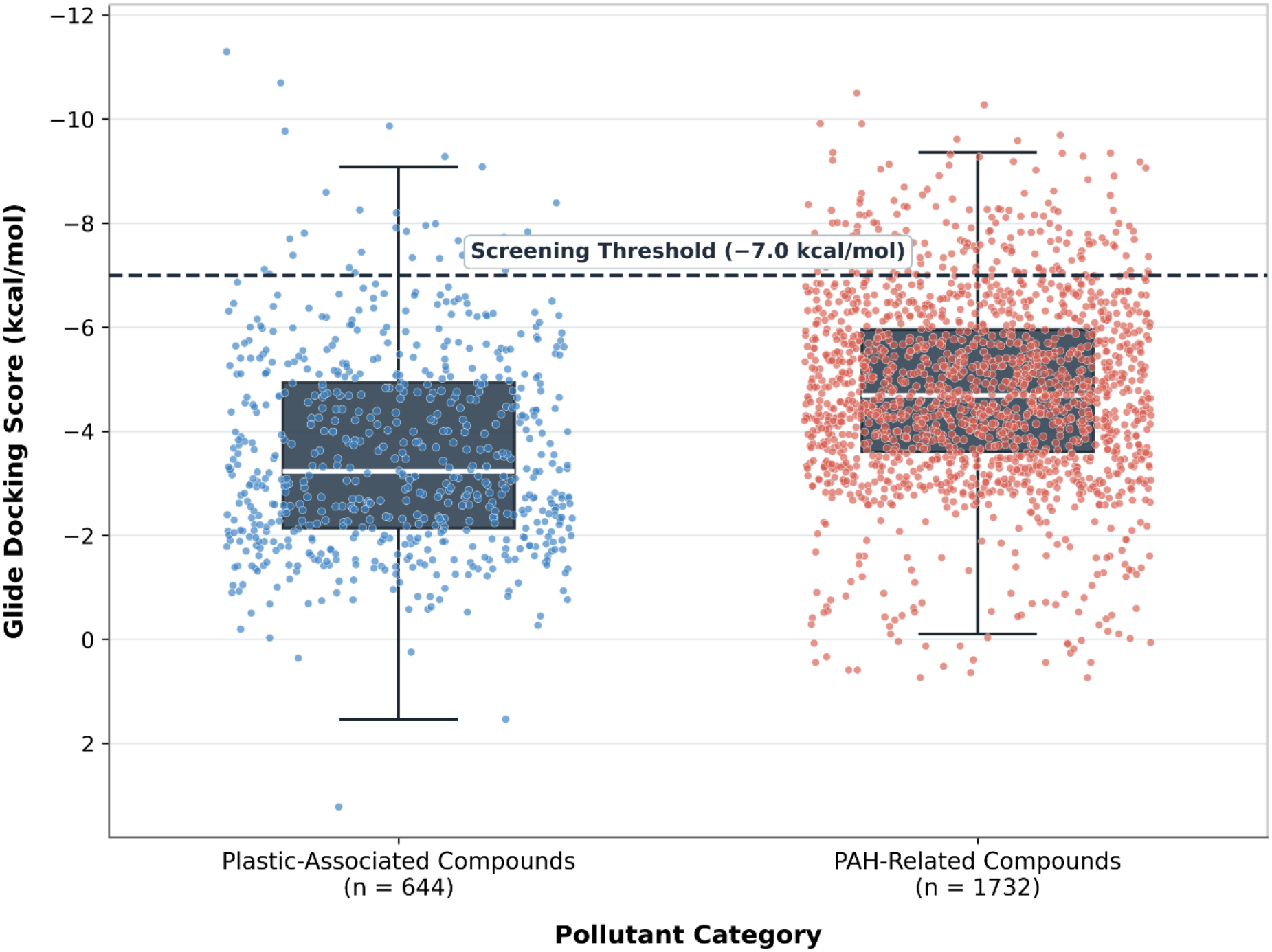
Distribution of docking scores for plastic-associated and PAH-related compounds. Points represent individual docking records; box plots summarize the distributions.

### 3.3. MM/GBSA analysis differentiated selected docking candidates

The presented MM/GBSA subset included strongly negative calculated binding-energy estimates for a number of plastic-derived chemicals and PAH derivatives. In the list of named compounds, the most negative estimate was assigned to the interaction between bis(2-ethylhexyl) benzene-1,2-dicarboxylate and 5XTB (−84.251 kcal/mol). Hydroxy-mono(2-ethylhexyl) benzene-1,2-dicarboxylate against 5XTB yielded an estimate of −78.147 kcal/mol. Epoxy-dihydroindeno[1,2,3-cd]pyrene and 3-hydroxybenzo[a]pyrene against 8H9P yielded estimates of −78.043 and −77.780 kcal/mol, respectively. Favorable estimates were demonstrated by selected compounds in more than one receptor. For instance, bis(2-ethylhexyl) benzene-1,2-dicarboxylate was included in favorably scored entries related to 5XTB, 5XTC, and 8H9P. In addition, epoxy-, hydroxyl-, and quinone-containing PAH derivatives were found among prioritized complexes. Selected estimates are presented in Table 1. MM/GBSA estimates complemented the docking-based assessment of selected complexes. No quantitative relationship between docking scores and MM/GBSA estimates was established. The components of the tabulated energy also varied within the receptor contexts. For example, while certain phthalate-related interactions with 5XTB demonstrated pronounced negative van der Waals and lipophilic terms, some oxygenated PAH interactions with 8H9P exhibited a strongly negative Coulombic term. The component profiles were analyzed together with total estimates and not taken into account independently as a possible binding mechanism.

**Table 1.** Selected Prime MM/GBSA binding-energy estimates for pollutant-mitochondrial receptor complexes.

| **Receptor identifier** | **Pollutant** | **Calculated ΔGbind (kcal/mol)** |
|---|---|---|
| 5XTB | Bis(2-ethylhexyl) benzene-1,2-dicarboxylate | −84.251 |
| 5XTB | Hydroxy-mono(2-ethylhexyl) benzene-1,2-dicarboxylate | −78.147 |
| 8H9P | Epoxy-dihydroindeno[1,2,3-cd]pyrene | −78.043 |
| 8H9P | 3-Hydroxybenzo[a]pyrene | −77.780 |
| 5XTB | 7,8-Epoxy-7,8-dihydrobenzo[a]pyrene | −77.003 |
| 5XTB | Indeno[1,2,3-cd]pyrene-dione | −76.630 |
| 5XTC | Bis(2-ethylhexyl) benzene-1,2-dicarboxylate | −75.879 |
| 8H9P | Bis(2-ethylhexyl) benzene-1,2-dicarboxylate | −75.048 |

### 3.4. Molecular dynamics analysis of the 8H9P complexes

#### 3.4.1. Root-mean-square deviation (RMSD)

Protein RMSD increased during the initial simulation period and subsequently fluctuated within broadly overlapping ranges across the three 8H9P complexes (Figure 4). The 3-hydroxybenzo[a]pyrene complex reached approximately 2.7-3.0 Å during the later trajectory. The bis(2-ethylhexyl) benzene-1,2-dicarboxylate complex exhibited somewhat greater deviations, fluctuating predominantly around 3.0-3.3 Å during the final 15 ns. The indeno[1,2,3-cd]pyrene-dione complex generally exhibited protein RMSD values of approximately 2.4–2.9 Å after the initial adjustment. Ligand RMSD profiles showed clearer differences between the systems. Bis(2-ethylhexyl) benzene-1,2-dicarboxylate exhibited comparatively limited deviations throughout the simulation. In contrast, 3-hydroxybenzo[a]pyrene showed substantial changes, including a pronounced increase around 40 ns followed by fluctuations at a higher RMSD level. Indeno[1,2,3-cd]pyrene-dione displayed increased deviations during approximately 35–50 ns and a further transient peak near 85 ns. These profiles indicate ligand-dependent structural changes over the sampled trajectories, without independently establishing retention or loss of the initial binding pose.

**Figure 4.**
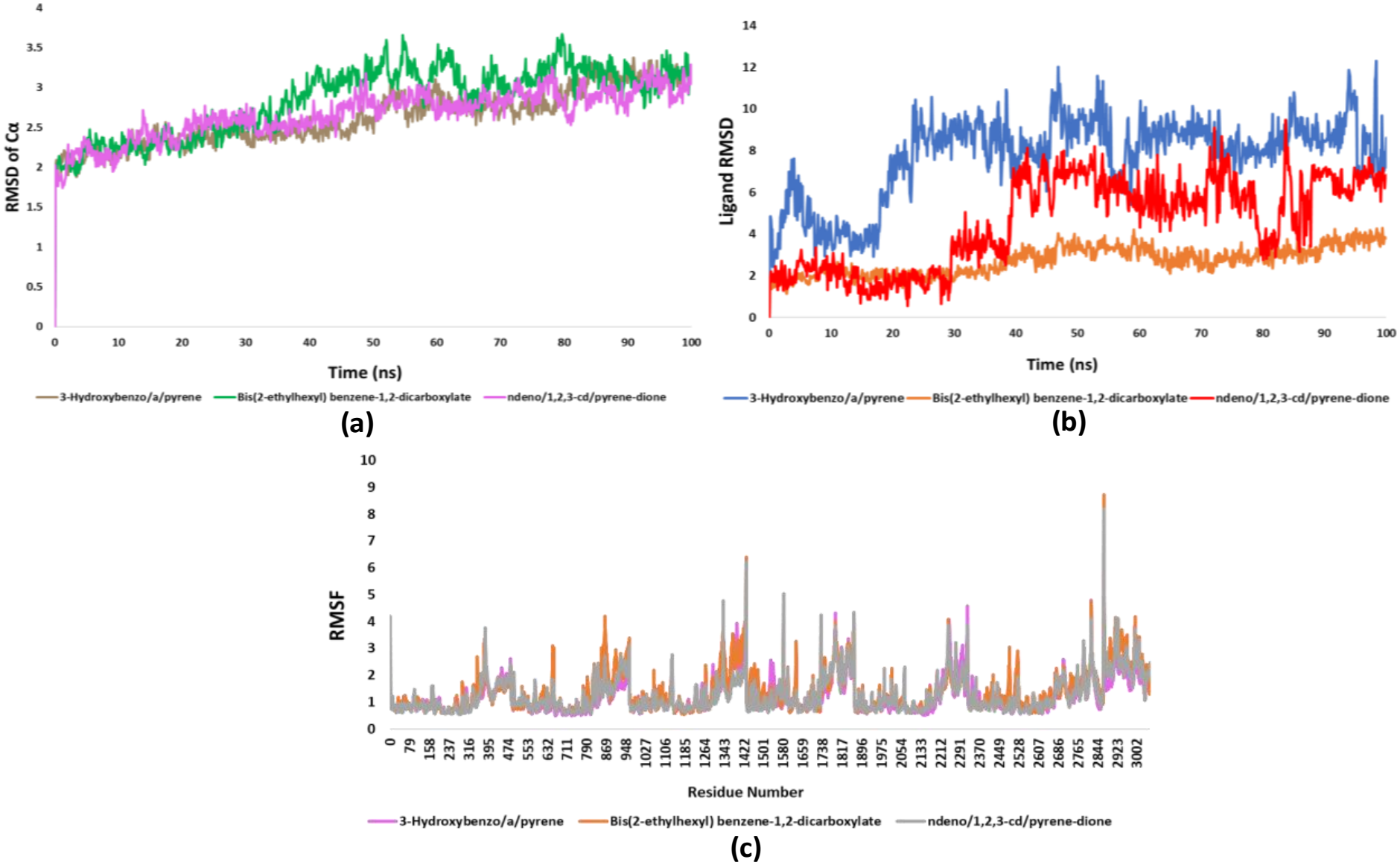
Molecular dynamics profiles of selected 8H9P complexes showing ligand-dependent structural deviations during the simulations.

#### 3.4.2. Root-mean-square fluctuation (RMSF)

The three complexes exhibited broadly similar RMSF profiles, with localized differences in fluctuation magnitude (Figure 4). Most plotted positions showed relatively low fluctuations, interrupted by distinct peaks. Increased fluctuations were apparent around residue indices 350–500, 800–950, 1250–1450, 1700–1850 and 2200–2350. The largest peak occurred near index 2850, reaching approximately 8–9 Å in the bis(2-ethylhexyl) benzene-1,2-dicarboxylate and indeno[1,2,3-cd]pyrene-dione complexes. These profiles indicate localized differences in positional mobility within the simulated receptor representation. Supplementary interaction diagrams showed contacts involving arginine and serine residues in selected 8H9P complexes (Supplementary Figure 1).

### 3.5. The 8KI3 and 5Z62 systems showed distinct patterns of molecular motion

The trajectories for 8KI3 containing either hydroxybenzo[a]pyrene or hydroxyindeno[1,2,3-cd]pyrene had various temporal patterns (Figure 5). There was an increase in protein RMSD over time, with hydroxyindeno[1,2,3-cd]pyrene having a higher late-trajectory deviation than hydroxybenzo[a]pyrene. Similarly, there was a marked change in ligand RMSD in both simulations: the initial part of the hydroxyindeno[1,2,3-cd]pyrene trajectory was characterized by lower RMSD values before an increase occurred, while there were higher deviations at the early stages of 3-hydroxybenzo[a]pyrene, with fluctuations following afterward. Flexibility was unevenly distributed among residues in the simulated structures. Supplementary interaction diagrams showed contacts involving Phe357, Gly431 and Arg375 for the hydroxyindeno[1,2,3-cd]pyrene compound, whereas contacts involving Phe357 and Arg375 were shown for 3-hydroxybenzo[a]pyrene (Supplementary Figure 2). This illustrates different interactions even with all the large-scale motions in both systems. In the case of 5Z62-3-hydroxybenzo[a]pyrene, protein RMSD was observed to increase at first and then gradually change in the latter part of the trajectory (Figure 6A). Ligand RMSD fluctuated throughout the trajectory, with an increase being seen in the latter part of the trajectory (Figure 6B). RMSF for the protein was relatively low in most parts of the structure, with some localized peaks (Figure 6C). A water-mediated interaction for the ligand hydroxyl group was illustrated in Supplementary Figure 3.

**Figure 5.**
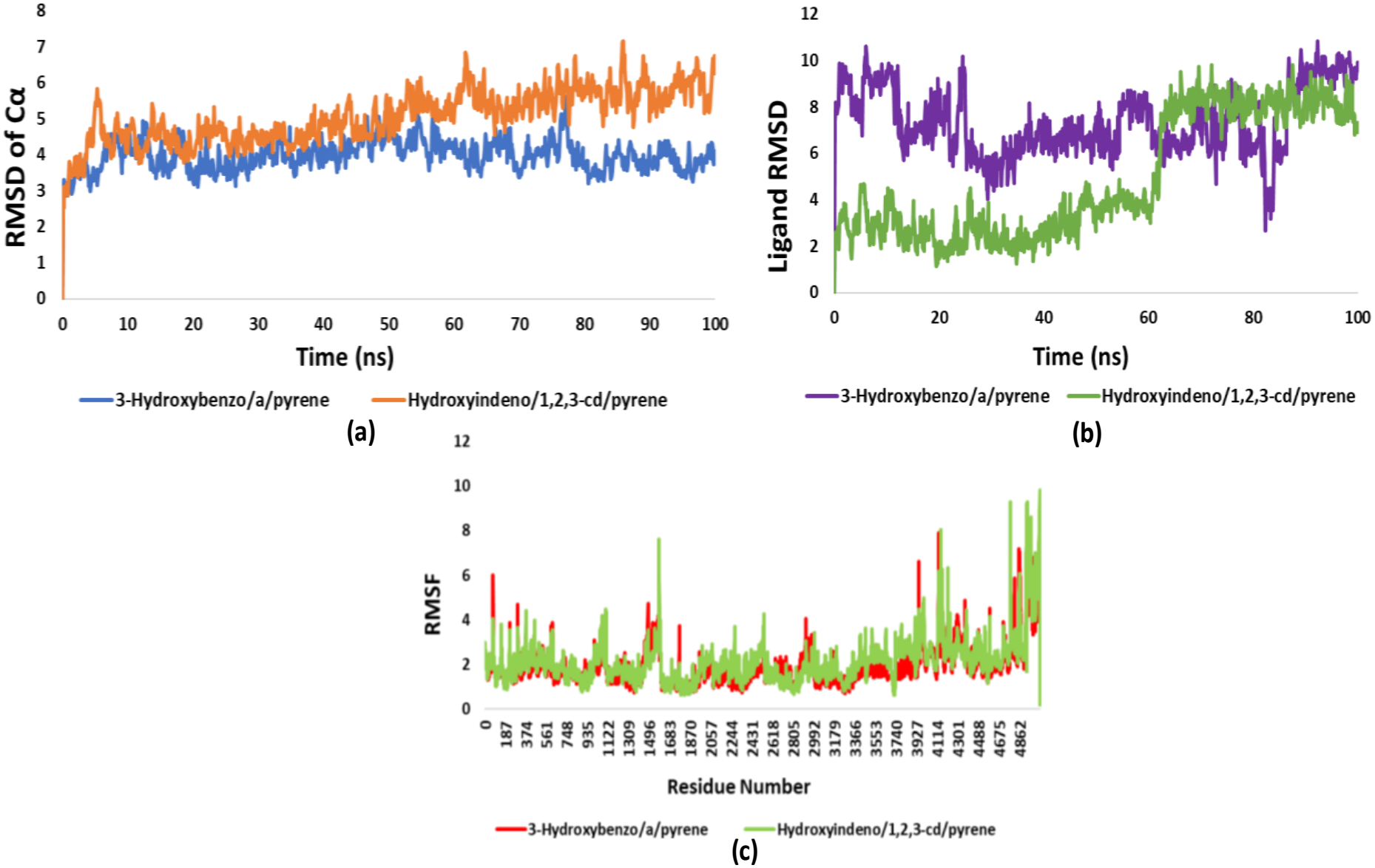
Protein RMSD, ligand RMSD and protein RMSF profiles of selected 8KI3 complexes.

**Figure 6.**
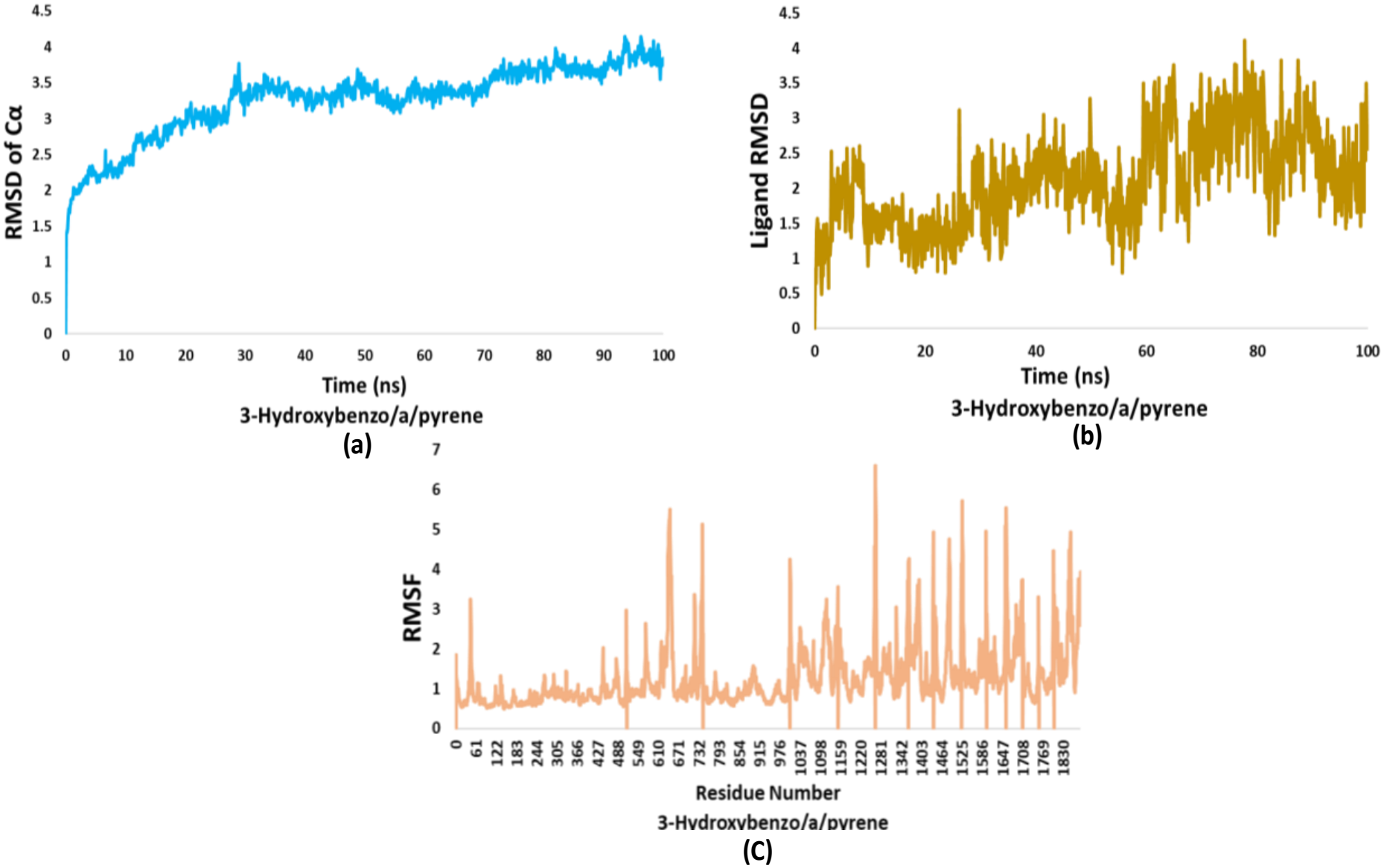
Molecular dynamics profiles of the 5Z62–3-hydroxybenzo[a]pyrene complex: (A) protein RMSD, (B) ligand RMSD and (C) protein RMSF.

### 3.6. The 5XTB trajectory showed extensive movement, whereas the 5XTC systems differed in their structural deviations

Ligand and protein RMSDs were highly deviant in the hydroxy-mono(2-ethylhexyl) benzene-1,2-dicarboxylate-5XTB complex throughout the depicted trajectory (Figure 7). Protein RMSD remained substantially elevated after the initial increase, despite subsequent fluctuations, while ligand RMSD frequently switched between states. The RMSF graph also showed strong fluctuations. These graphs do not confirm the stability of the structure or the preservation of the initial pose of this complex. The structure of the corresponding ligand can be seen in Supplementary Figure 4. Two 5XTC complexes presented more limited but nevertheless different graphs (Figure 8). The dihydroxy-dihydroindeno [1,2,3-cd]pyrene-bound complex demonstrated a lower RMSD value of the protein than the bis(2-ethylhexyl) benzene-1,2-dicarboxylate-bound one. The ligands’ RMSD values became smaller in the final stage of the simulation for the PAH complex, while the other complex stayed at a relatively higher RMSD. Both 5XTC complexes demonstrated local peaks of RMSF in the background of more limited fluctuations over a considerable portion of the complex structure. Supplementary interaction diagrams showed a contact involving Leu100 and an ester oxygen of bis(2-ethylhexyl) benzene-1,2-dicarboxylate. The dihydroxy-dihydroindeno[1,2,3-cd]pyrene diagram showed hydroxyl-group contacts involving Met141 and Asn97 (Supplementary Figure 5).

**Figure 7.**
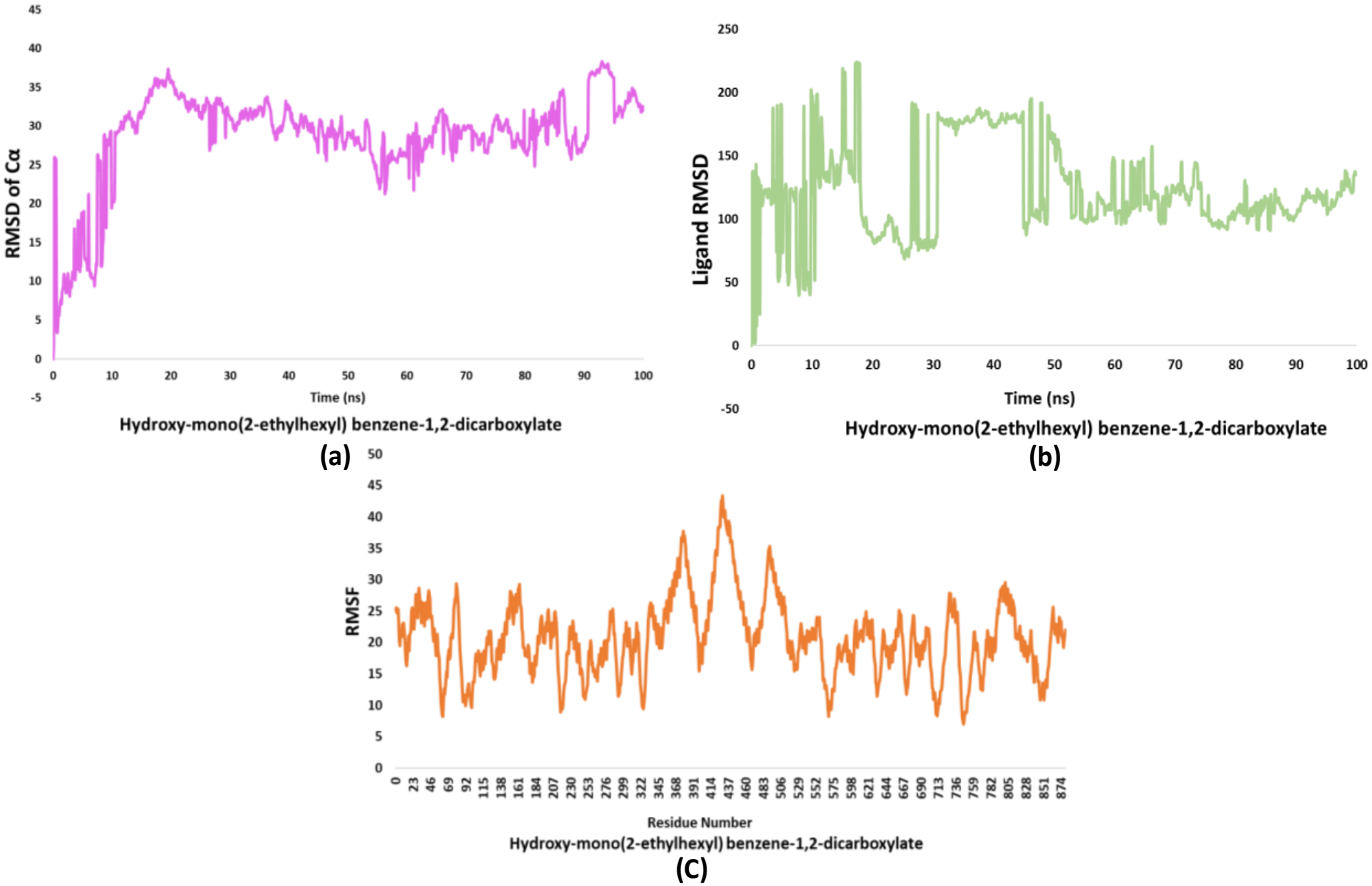
Molecular dynamics profiles of the 5XTB-hydroxy-mono(2-ethylhexyl) benzene-1,2-dicarboxylate complex: (A) protein RMSF, (B) protein RMSD and (C) ligand RMSD.

**Figure 8.**
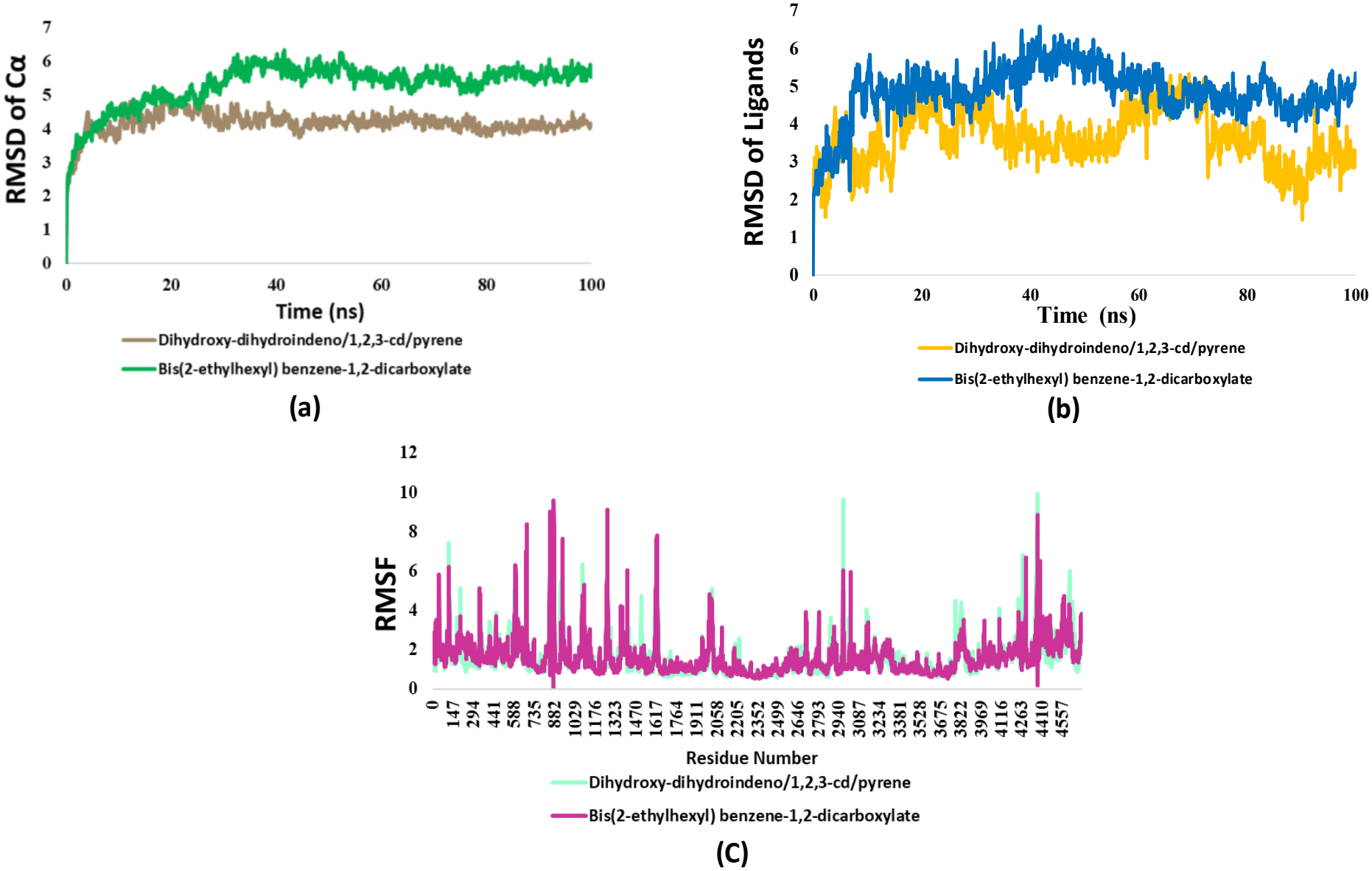
Protein and ligand RMSD and protein RMSF profiles of the two selected 5XTC complexes.

### 3.7. The carbonaceous surrogate accommodated selected aromatic pollutants

The carbon surface models demonstrated that the selected pollutants were located in intersheet or surface-associated zones of the carbonaceous surrogate (Figure 9). The molecular and surface models depicted close proximity of the pollutants to the oxidized aromatic core of the surrogate. The most favorable carbon-surface GlideScore was obtained for 3-hydroxyindeno[1,2,3-cd]pyrene, at −11.042, followed by indeno[1,2,3-cd]pyrene at −10.884. Similarly, benzo[a]pyrene and the oxygenated derivatives demonstrated favorable predicted association, with close scores for some related compounds. The rankings according to GlideScore, total Glide energy, and Emodel were not identical. While the hydroxylated indeno compound was highest scoring for GlideScore, the corresponding dione was lowest scoring for the total Glide energy and Emodel. Therefore, the descriptors reflected different characteristics of the predicted surface-associated poses. Some of the compounds appeared in both the favorable carbon-surface data and the mitochondrial interaction data. Such compounds were identified as candidates that were able to have favorable association in the two independently simulated environments. The calculations did not show the release of pollutants from carriers, transfer to proteins, and mitochondrial delivery. Selected carbon-surface docking scores and associated scoring descriptors are presented in Table 2.

**Figure 9.**
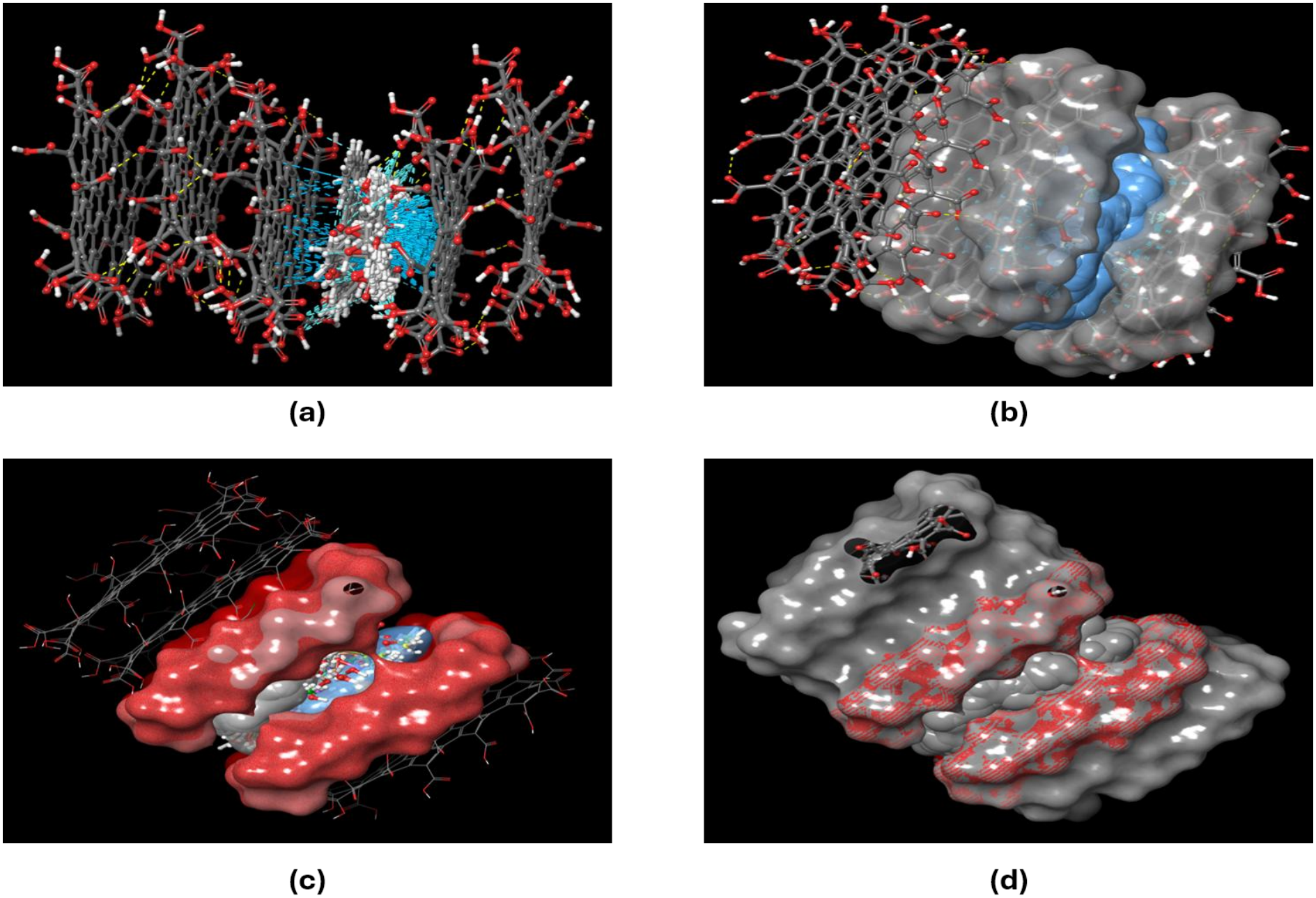
Predicted docking poses of selected aromatic pollutants associated with the carboxyl-functionalized graphene oxide surrogate.

**Table 2.** Selected docking-derived interaction profiles of pollutants associated with the carboxyl-functionalized graphene oxide surrogate.

| **Pollutant** | **GlideScore** | **Total Glide energy (kcal/mol)** | **Emodel** |
|---|---|---|---|
| 3-Hydroxyindeno[1,2,3-cd]pyrene | −11.042 | −41.912 | −70.490 |
| Indeno[1,2,3-cd]pyrene | −10.884 | −41.981 | −69.386 |
| Epoxy-dihydroindeno[1,2,3-cd]pyrene | −10.804 | −42.556 | −70.870 |
| Indeno[1,2,3-cd]pyrene-dione | −10.755 | −46.097 | −76.183 |
| Dihydroxy-dihydroindeno[1,2,3-cd]pyrene | −10.640 | −44.545 | −72.893 |
| Benzo[a]pyrene-1,6-dione | −10.320 | −44.721 | −72.414 |
| Benzo[a]pyrene-3,6-dione | −10.309 | −44.492 | −71.997 |
| Benzo[a]pyrene | −10.297 | −40.166 | −64.979 |

## 4. Discussion

This study observed a diverse range of interaction profiles between environmental pollutants and mitochondrial receptors. High scores were obtained not only for interactions between oxygenated PAHs but also for plastic-associated compounds, showing that even structurally different molecules can exhibit favorable interactions under specific mitochondrial conditions. The main benefit of the present calculations is finding candidate pollutant-target relationships for experimental validation, but not proving any direct inhibition of mitochondrial function caused by screened molecules. Mitochondrial dysfunction can occur through several mechanisms. Environmental factors may influence respiration, membranes, DNA, oxidative stress, and mitochondria; these processes may be triggered by different factors, but the outcomes can be the same (Reddam et al., 2022). Recent findings also show that nanoparticles affect mitochondrial structure and cell death (Liu et al., 2025). Currently, the computations are made concerning only a limited number of this spectrum of influences: molecular recognition between selected chemical moieties and chosen mitochondrial receptors. Unequal docking scores cannot be considered as biological selectivity towards certain targets. Among other aspects that influence docking are the choice of the receptor itself, the structure of the receptor pocket, ligand size, and its accessibility (Paggi et al., 2024).

A number of oxygenated PAH derivatives was identified as having high scores among the interactions. Configurations of representatives featured aromatic interaction together with hydrogen bonds and other polar interactions. A plausible explanation of these observations is that fused aromatic ring systems form nonpolar contacts, whereas oxygen substituents have an impact on ligand orientation in specific cavities. However, these findings cannot serve as proof that oxidation improves mitochondrial binding capacity toward the pollutant. Such conclusions can be made only in the case of comparing systematically both parent molecule and transformation product in the same environment of the receptor. The findings suggest considering the transformation products together with the parent compounds in screening libraries. The results of experimental studies have shown that the interaction of mitochondria with PAHs can occur in different ways except for noncovalent interactions. For example, cytochrome c is capable of oxidizing both some PAHs and metabolites of these compounds resulting from the hydroxylation reaction, which is catalyzed by cardiolipin-containing membrane (Lopes et al., 2024). Thus, the environment around the mitochondrial protein affects both pollutant binding and its transformation. In the current calculations, we assumed the possibility of only noncovalent interaction. Among the highly ranked interactions and predictions using docking and MM/GBSA, plastic-associated compounds were detected. The presence of phthalates could be explained by the existence of their aromatic group, flexible side-chain, and oxygen-containing group, which enables numerous contacts. However, this conclusion requires additional investigation, particularly in comparison with different proteins, but it depends on the used protein structure. These molecular observations should be differentiated from the effects of whole nanoparticles as these calculations cannot take into account these properties.

The predicted associations are pertinent to studies of particulate exposure-induced mitochondrial stress in the literature. In particular, reports describe oxidatively mediated and mitochondrial reactions to nanoparticle exposure, including changes in membrane potential, mitochondrial transcription, and Complex I functionality (Mishra et al., 2026b). This research involved using cell-based assays together with structural calculation of oxidized plastics. However, the present study has increased the computation of more ligands and receptors despite the fact that previous observations have not confirmed each association. In summary, both sets of observations point to the need to study how molecular recognition and functional disruption are related. Association at a functionally significant region can affect substrate entry or protein conformation, while association at a different region can have no observable effects on function. Establishing the connection between these two phenomena will require identifying the actual binding site and its accessibility within the full set of mitochondrial components. The current findings thus support investigating specific mitochondrial proteins rather than claiming that one respiratory complex is the most sensitive to pollutants. Claims that certain complexes are more vulnerable than others should be based on consistent structural and functional analyses of all target molecules.

Variations in the distribution of the docking and MM/GBSA scores indicate that the two scoring techniques offer different information regarding the selected protein-ligand complexes. Whereas docking mainly deals with ranking poses and scoring them roughly, MM/GBSA offers further energetic and solvation effects. Inconsistencies could be useful in prioritizing the results, but inconsistencies cannot mean that one calculation or the other is wrong. Both methods are still highly dependent on the way structures are prepared and modeled (Genheden & Ryde, 2015; Paggi et al., 2024). Energy terms alone would disqualify claims of the same binding mechanism for all the compounds in the group. The interactions with the phthalate demonstrated high van der Waals and lipophilic contributions, whereas the PAH interactions had significant Coulombic contributions. Nevertheless, favorable electrostatic contributions can be offset by desolvation, and each component alone is not sufficient to identify the dominant physical force of binding (Genheden & Ryde, 2015). The trajectory analysis also demonstrates why static rankings should be followed by the dynamic approach. Some ligands exhibited limited flexibility, while others experienced significant repositioning even if their starting orientation was favorable. The RMSD of the ligand for bis(2-ethylhexyl) benzene-1,2-dicarboxylate in the 8H9P case was rather small, while PAH derivatives experienced substantial shifts. In the 5XTB case, substantial deviations were observed, contradicting the statement on general structural stability. Such observations should encourage further research rather than coming to conclusions regarding binding/unbinding. There can be various causes behind such a deviation, such as ligand displacement, movement of the receptor itself, alignment process, or errors in the simulation. On the other hand, limited structural fluctuations over the sampled trajectory does not mean high affinity or long dwell time.

The carbonaceous-surrogate docking calculations yielded favorable predicted associations for selected parent PAHs and their oxygenated derivatives. A few additional compounds were found as promising candidates for favorable mitochondrial interaction. Such an overlapping area offers the basis for the study of the possible transfer of pollutants associated with carriers to mitochondrial proteins, but it does not provide enough evidence that there may be some connection between the two areas. Sorption on black carbon may decrease the free part of organic pollutants (Cornelissen et al., 2005). It is possible for a carrier to have such affinity towards the pollutant as to decrease its concentration. A more favorable surface-docking score does not necessarily indicate greater bioavailability or toxicity. The following examples of nanoplastic-PAH studies illustrate carrier effect context dependency. Selected conditions of co-exposure demonstrated reduced developmental toxicity and reduced accumulation of PAHs, in addition to altered mitochondrial energy metabolism (Trevisan et al., 2019). The following experiments explored the influence of the particles’ association with PAH localization and mitochondrial toxicity (Trevisan et al., 2020). These findings encourage the separate study of pollutant retention, absorption, and redistribution in the presence of particle carriers. New experiments demonstrated enhanced PAH uptake and transportation by nanoplastics and activation of a cell stress-induced transcriptional response in an intestinal co-culture (Schiferle et al., 2025). Such findings confirm the potential increase in chemical availability due to carrier association under certain conditions. However, polymeric particles differ greatly from the graphene oxide surrogate used in this work, and the intestinal transport does not imply mitochondrial delivery by black carbon. The present study thus lends support to the carrier-to-target conditional hypothesis in that the selected pollutants could interact with the carbonaceous interface and, on being released, would interact with some proteins if at all they are able to access the mitochondria.

Limitations were imposed on the scope of the research work. The docking threshold is a selection operational parameter and not a calibrated affinity cutoff value. Variability in the receptor preparations and the availability of multiple conformational states of the receptors preclude any direct comparison of receptor sensitivities. In addition, interpretation of the findings depends on the consistency in mapping from receptor file, chain, and binding region to protein name. These values for MM/GBSA are a chosen subset. The incompletely documented selection criteria limit interpretation of the MM/GBSA subset relative to the complete docking screen. Although “Fragment,” the entry of an unknown ligand, was included in the base dataset, it was not used in the lead compound analysis due to the uncertainty of its chemical structure. The simulations were performed using certain configurations over short trajectories. Interpretation of simulation output is dependent on the assembly, environment, alignment process, and sampling process. Further simulations and contact analysis would assist in reproducing the findings. The carbonaceous surrogate used in this research was an interface model that was a simplified oxidized interface that did not reproduce the heterogeneity of environmental black carbon. The simulations performed did not account for the adsorption equilibrium, desorption, transport through cells, and pollutant concentration on the mitochondrial sites. The docking scores and protein MM/GBSA cannot be used to derive transfer free energy. Experimental validation must separate the pollutant’s chemical effects from the particle’s effects by comparing the free pollutant, unloaded carrier, and pollutant-loaded carrier under similar exposure conditions. Testing the amount of release of the pollutant and the chemical load of the mitochondria would assist in the correlation between exposure and the ability to reach the targets. Respiration testing is to be carried out along with other tests like ATP synthesis, membrane potential, and oxidative stress. Multiparametric cell-based analysis serves as an excellent tool for differentiating respiratory inhibition from other forms of toxicity (van der Stel et al., 2020).

This study builds on previous research into chemical-specific mitochondrial and epigenetic responses to benzo[a]pyrene and anthracene (Bhargava et al., 2020) and also common and particle-specific mitochondrial stress responses due to exposure to ultrafine particulate matter, black carbon and polystyrene nanoplastics (Mishra et al., 2026a). With the investigation of candidate pollutant-protein interactions and its correlation to a simple carbonaceous surface, the current study ties these biological observations to molecular hypotheses that can be tested experimentally. This allows for an investigation of how the chemical specificity and particle binding may affect mitochondrial toxicity, but leaves the functional inhibition, pollutant release, and mitochondrial delivery to be determined experimentally.

## 5. Conclusion

Building on earlier evidence of PAH-specific mitochondrial and epigenetic responses, this study extends the investigation to predicted interactions of PAHs, their transformation products and plastic-associated chemicals with mitochondrial protein receptor preparations. Docking and MM/GBSA analyses identified candidate pollutant-protein interactions for further investigation, while molecular dynamics revealed distinct structural behaviour among selected complexes. The substantial deviations observed in the evaluated 5XTB system emphasize that favourable static scores alone do not establish persistent binding or functional inhibition. The graphene oxide-based carbonaceous interface model provided a complementary framework for examining predicted pollutant–surface association. Together, these analyses support the separate assessment of mitochondrial protein recognition and carbonaceous carrier association, without establishing pollutant release, cellular transport or mitochondrial delivery. Experimental studies integrating pollutant release and uptake measurements with mitochondrial functional assays are needed to determine whether these predicted interactions contribute to oxidative stress and downstream mitoepigenetic responses.

## Abbreviations

ATP: adenosine triphosphate
GO: graphene oxide
MD: molecular dynamics
MM/GBSA: molecular mechanics/generalized Born surface area
mtDNA: mitochondrial DNA
OPLS4: Optimized Potentials for Liquid Simulations, version 4
PAHs: polycyclic aromatic hydrocarbons
PDB: Protein Data Bank
RMSD: root-mean-square deviation
RMSF: root-mean-square fluctuation
ROS: reactive oxygen species

## Declaration

### Ethics approval and consent to participate

The study received approval from the Institutional Ethics Committee (IEC) of ICMR-NIREH under reference number INTR-IM-2024-00063 **(PKM).**

### Availability of data and materials

Data will be made available on request.

### Authors’ contributions

PKM: Conceptualization, Supervision, Writing - original draft, Writing - review & editing. VG: Methodology, Writing - original draft, Visualization. RK: Methodology, Writing - original draft, Visualization. US: Methodology, Writing - original draft, Visualization. RPT: Investigation, Formal analysis. DD: Writing - review & editing. RKN: Formal analysis. RT: Data curation, Writing - review & editing. PG: Formal analysis, Visualization. RKS: Writing - review & editing.

## Acknowledgments

The authors are thankful to Mr. Sagar Patel for his technical assistance.

