## Supplementary Figure S1, Supplementary Figure S2, Supplementary Figure S3, Supplementary Figure S4, Supplementary Figure S5 for "*In Silico* Profiling of Pollutant Interactions with Mitochondrial Proteins and a Graphene Oxide-Based Carbonaceous Surface Model"

### Slide 1
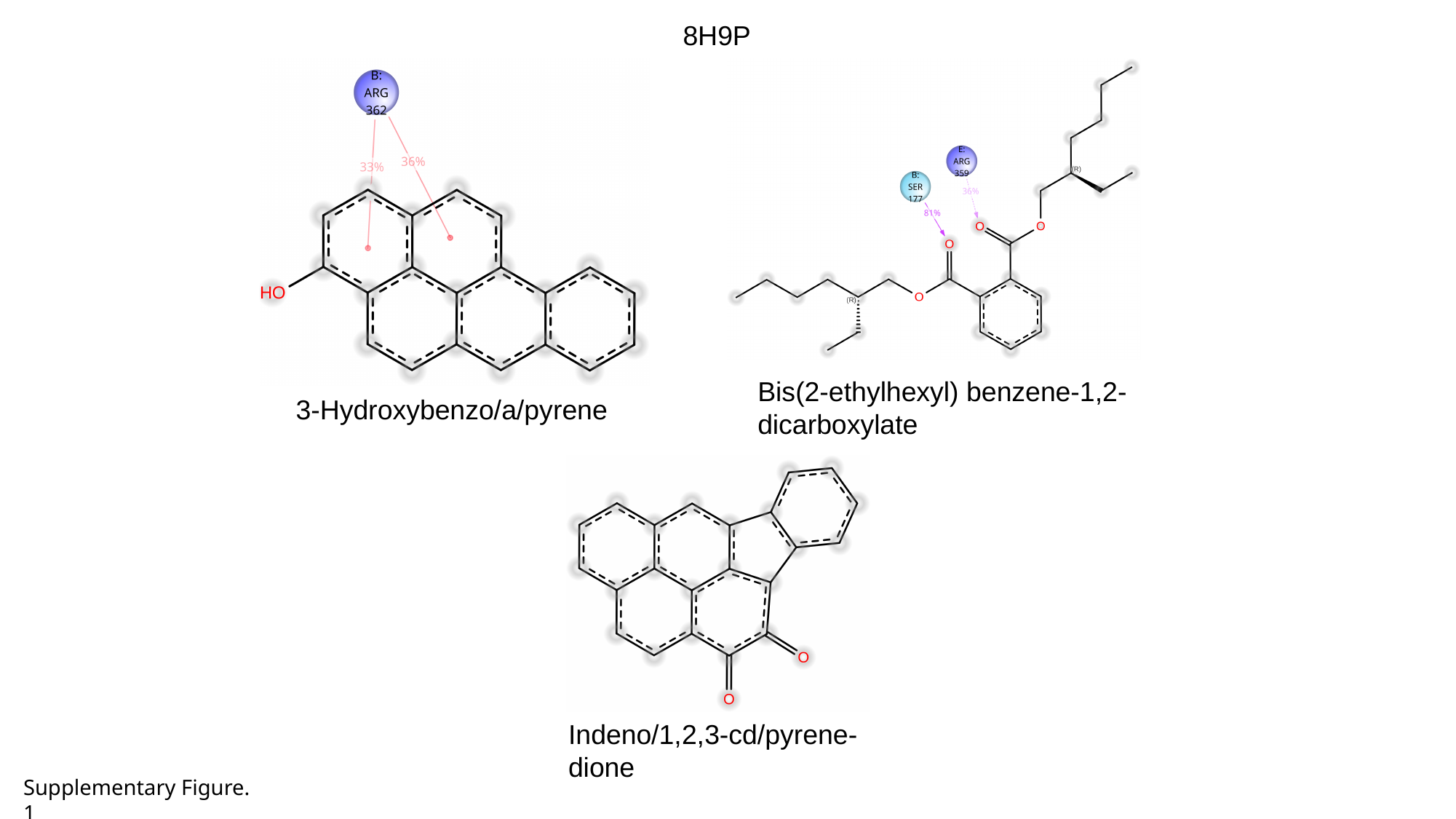

8H9P
Bis(2-ethylhexyl) benzene-1,2-dicarboxylate
3-Hydroxybenzo/a/pyrene
Indeno/1,2,3-cd/pyrene-dione
Supplementary Figure. 1

### Slide 2
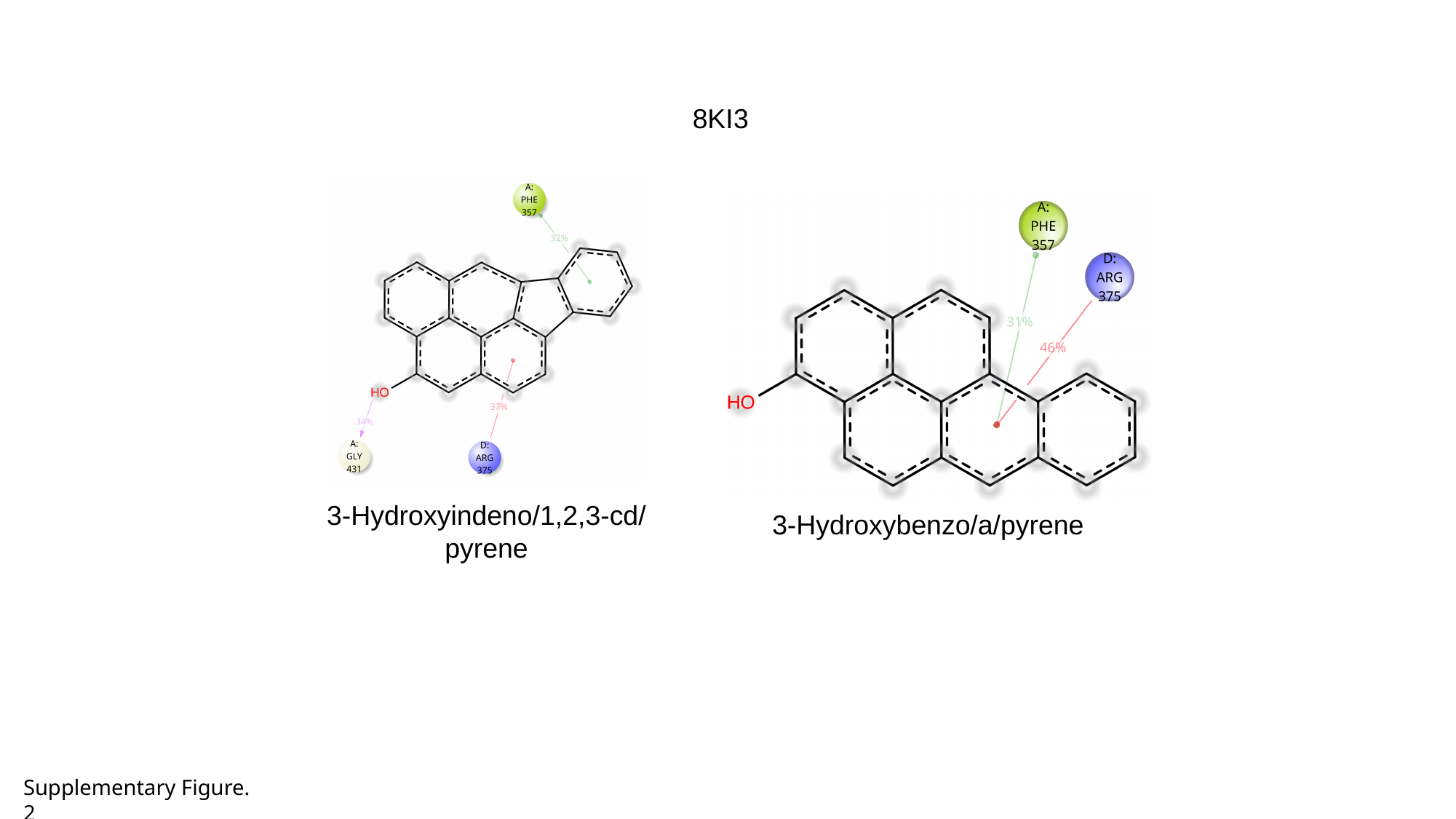

8KI3
3-Hydroxyindeno/1,2,3-cd/pyrene
3-Hydroxybenzo/a/pyrene
Supplementary Figure. 2

### Slide 3
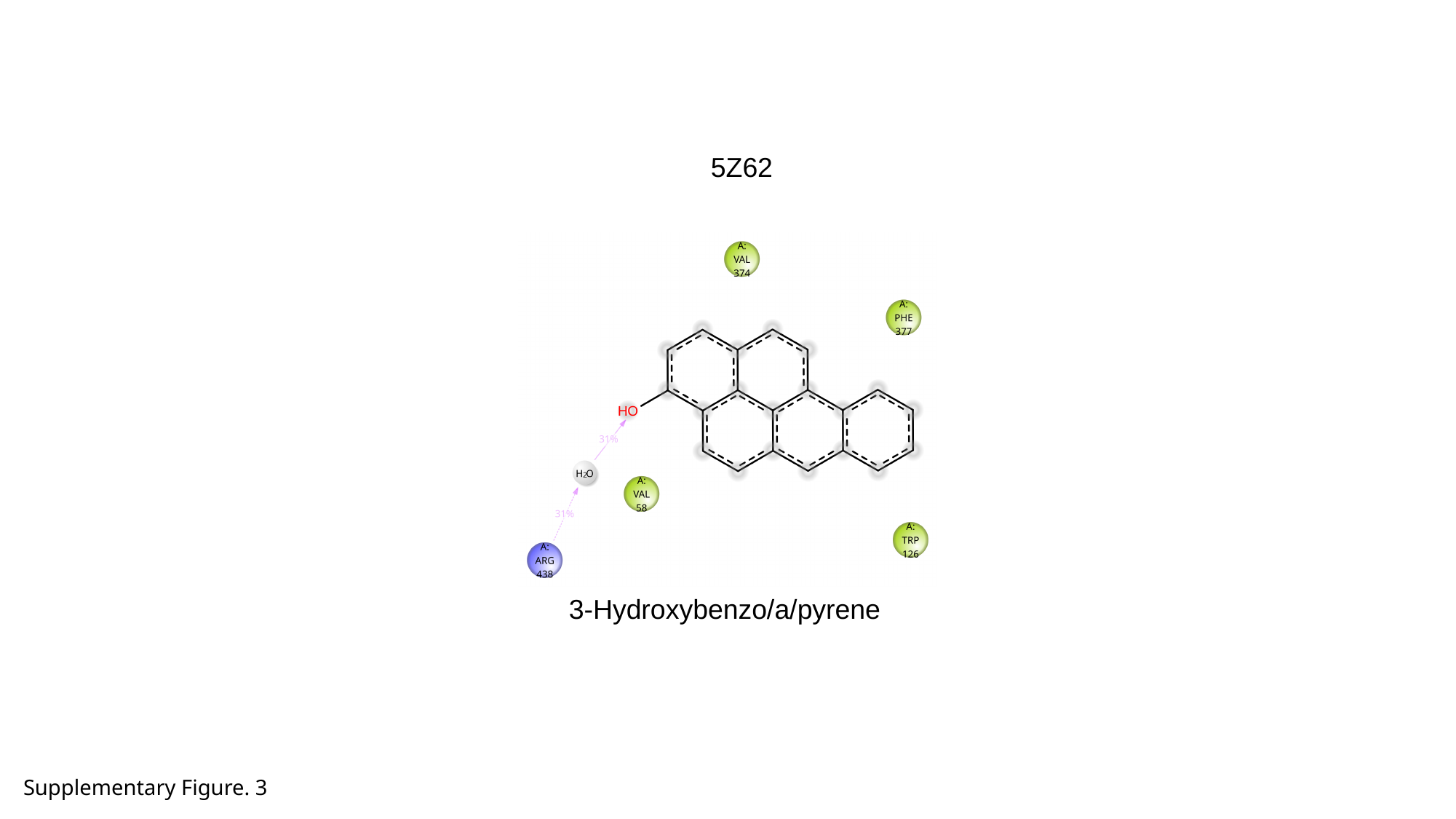

5Z62
3-Hydroxybenzo/a/pyrene
Supplementary Figure. 3

### Slide 4
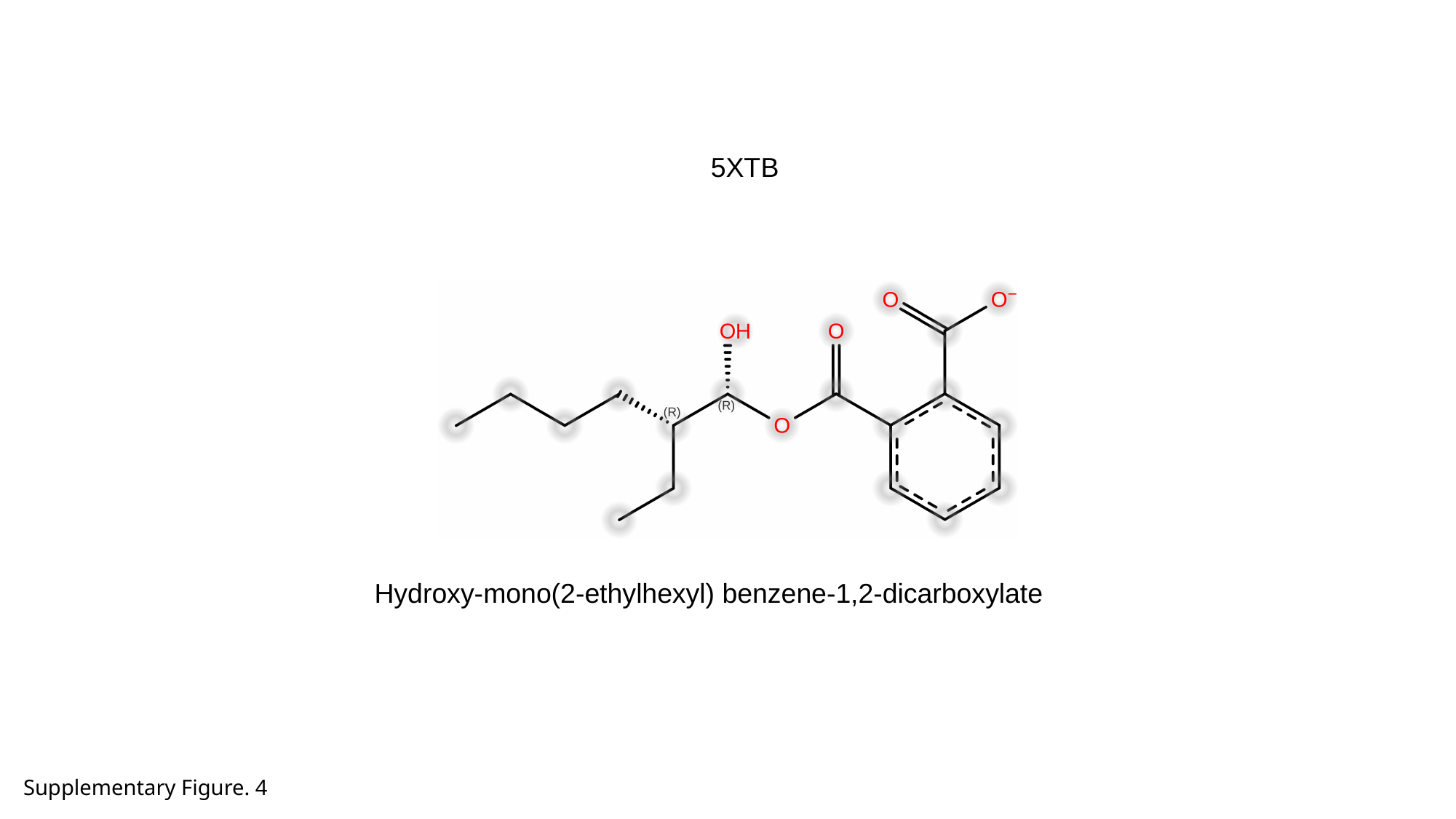

5XTB
Hydroxy-mono(2-ethylhexyl) benzene-1,2-dicarboxylate
Supplementary Figure. 4

### Slide 5
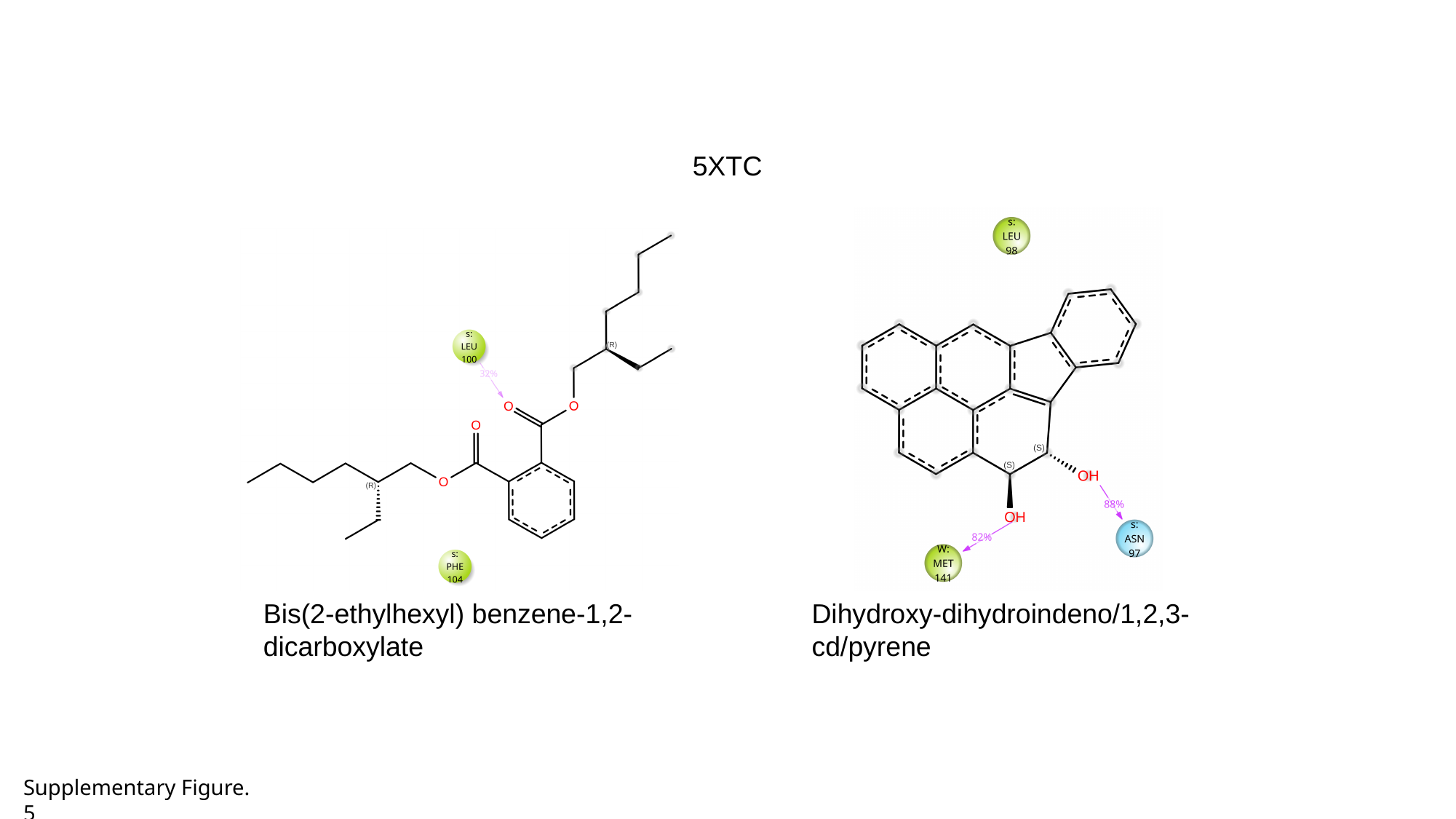

5XTC
Bis(2-ethylhexyl) benzene-1,2-dicarboxylate
Dihydroxy-dihydroindeno/1,2,3-cd/pyrene
Supplementary Figure. 5
